# The contact-dependent growth inhibition locus cdiBAI contributes to UPEC survival during prolonged ampicillin exposure in a bladder epithelial infection model

**DOI:** 10.64898/2026.12.13.773750

**Authors:** Maciej Obrębski, Jakub Czarnecki, Rafał M. Kiełkiewicz, Jakub P. Piwowarski, Marcin Równicki

## Abstract

Uropathogenic *Escherichia coli* (UPEC) can persist within bladder epithelial cells despite antibiotic treatment, providing a potential source of recurrent urinary tract infections. Contact-dependent growth inhibition (CDI) promotes antibiotic persistence in bacterial cultures, but its contribution to UPEC survival under antibiotic pressure in the epithelial environment remains unclear. Here, we show that CDI contributes to intracellular UPEC recovery after prolonged ampicillin exposure in a T24 bladder epithelial infection model. Deletion of the CDI locus in UPEC 536 reduced intracellular bacterial recovery by approximately 27% across three independent experiments, and plasmid-based complementation restored intracellular bacterial recovery. This phenotype occurred in strains with comparable planktonic growth kinetics and identical ampicillin susceptibility, without evidence of stable resistance among recovered bacteria. Fluorescence imaging confirmed renewed reporter expression after ampicillin withdrawal, and longitudinal monitoring of both WT and ΔCDI revealed heterogeneous kinetics of regrowth. Differences in bacterial transcript levels were most pronounced immediately after antibiotic withdrawal: wild-type-infected monolayers contained higher 16S rRNA-normalized *murA*, *ftsZ*, *rpoD*, and *lon* transcript levels than mutant-infected monolayers. These differences largely disappeared by 4 h, while *cdiA* transcript abundance in wild type declined during recovery. CDI status was also associated with differences in extracellular IL-8 accumulation during a compartment- and phase-dependent epithelial response. These findings extend the role of CDI from culture-based antibiotic persistence to UPEC survival under prolonged antibiotic pressure in an epithelial infection model, providing a basis for investigating bacterial interaction systems in host-associated reservoirs relevant to recurrent urinary tract infections.

**Author Summary:** Urinary tract infections often return after antibiotic treatment, even when the bacteria remain susceptible to the antibiotic. One possible reason is that some bacteria survive inside the cells lining the bladder and start growing again after this treatment ends.

Contact-dependent growth inhibition (CDI) is a system that allows bacteria to deliver toxins to neighboring bacteria through direct contact. CDI-mediated interactions can also occur between bacteria carrying the same CDI system, which are normally protected against the toxin. Previous studies have linked CDI to survival during antibiotic treatment in bacterial broth cultures. We asked whether it also helps bacteria survive treatment inside bladder cells.

Using a human bladder cell model, we recovered fewer bacteria from inside the cells after prolonged antibiotic treatment when CDI was disabled. Restoring CDI increased the number of bacterial recovered, bringing it closer to the level seen with the original strain. Surviving bacteria grew again after antibiotic removal. These findings suggest that CDI may help bacteria survive antibiotic treatment inside bladder cells, where surviving bacteria could contribute to recurrent urinary tract infections.

## Introduction

Antibiotic treatment of urinary tract infection (UTI) does not always prevent recurrence, raising the question of how bacterial populations capable of initiating another episode survive between infections [1,2]. Uropathogenic *Escherichia coli* (UPEC), the leading cause of UTI, can invade the bladder epithelium and establish intracellular bacterial communities and quiescent reservoirs [1,3,4].

Although recurrent infections can originate from extraurinary sources, including the intestinal microbiota [2,5], experimental studies have shown that UPEC can remain within the bladder after antibiotic treatment and re-emerge from intracellular reservoirs [3,6]. Evidence for an intracellular niche in humans includes bacterial communities in exfoliated urothelial cells from women with acute cystitis and tissue-resident bacteria in bladder biopsies from women with recurrent UTI [7,8]. Although the contribution of these reservoirs to individual episodes of recurrence remains difficult to establish, antibiotics that suppress extracellular UPEC do not necessarily eradicate bacteria within bladder tissue [6]. More recent observations in a murine UTI model demonstrated that bacteria can remain recoverable from the bladder despite repeated antibiotic treatment and without evidence of acquired antibiotic resistance [9]. Together, these observations indicate that clearance of bacteria from the urine may leave behind populations within the bladder that retain the capacity for renewed growth. Identifying the bacterial determinants that support their maintenance during antibiotic exposure is therefore important for understanding the persistence of UPEC beyond the acute episode.

Survival during antibiotic treatment depends on both bacterial physiology and the conditions under which bacteria encounter the drug. Antibiotic tolerance allows bacteria to survive bactericidal exposure for longer without an increase in the minimum inhibitory concentration; persistence describes this behavior in a subpopulation that survives longer than the majority of susceptible cells [10]. In UTI, the relative contributions of antibiotic tolerance, phenotypic persistence and protection conferred by intracellular localization remain poorly understood. These mechanisms are not mutually exclusive and may collectively account for the incomplete eradication of UPEC from bladder tissue [11]. In UPEC, quiescence and antibiotic persistence have been shown to represent related but distinct physiological phenomena, emphasizing that growth restriction alone does not establish a persister phenotype [12]. Studies of intracellular pathogens like *Salmonella* in macrophages have shown that host-cell uptake can induce persister formation and that the regulation of bacterial dormancy differs between cellular niches [13–15]. Physiological heterogeneity has also been demonstrated directly in intracellular UPEC populations, with fluorescence-based observations revealing distinct replicative and metabolic states in a macrophage infection model [16]. In UPEC, bladder-chip experiments have shown that intracellular communities can survive antibiotic exposure and resume growth after drug removal [17]. Environmental conditions that promote tolerance can also mask the contribution of individual persistence determinants [18]. In a murine UTI model, bacterial replication dynamics differed substantially between anatomical sites, highlighting the importance of the infection microenvironment in interpreting antibiotic survival [9]. Consequently, observations made in bacterial cultures cannot necessarily be extrapolated to host-associated populations. These observations raise the question of whether bacterial interaction systems associated with antibiotic persistence in culture also contribute to UPEC survival in the epithelial environment.

Within this host-associated environment, interactions among bacteria may provide an additional means of shaping antibiotic survival. UPEC can form densely packed intracellular communities [4], creating opportunities for contact between neighboring cells. Contact-dependent growth inhibition (CDI) is one such system of interaction. CDI uses the CdiB–CdiA two-partner secretion apparatus to display a toxin-bearing effector and deliver its C-terminal toxin into neighboring bacteria; the cognate immunity protein CdiI neutralizes toxin activity [19,20]. In UPEC 536, CdiA recognizes OmpC-OmpF receptors and preferentially interacts with receptors from related isolates, supporting a role for CDI in interactions among sibling cells [21]. Such interactions can generate antibiotic-tolerant persisters within clonal populations when immunity is insufficient. Ghosh et al. linked CDI-mediated persister formation to a feed-forward mechanism involving (p)ppGpp and Lon-dependent immunity-protein degradation, and reported reduced antibiotic survival after disruption of the toxin-immunity module in UPEC 536 [22]. Dense intracellular UPEC communities provide a plausible setting for contact-dependent interactions [23]. In a murine cystitis model, Anderson et al. observed large intracellular bacterial communities formed by a UTI89 ΔcdiA mutant during early infection, suggesting that CdiA may influence intracellular community development [24]. However, whether CDI also contributes to the survival of UPEC populations within bladder epithelial cells during antibiotic exposure remains unresolved [25].

Here, we tested whether CDI contributes to intracellular UPEC survival under prolonged antibiotic pressure and investigated the transition from treatment to post-antibiotic regrowth and reinfection. Using UPEC 536 and its isogenic CDI-deficient mutant in a T24 bladder epithelial monolayer model, we examined intracellular bacterial recovery, post-antibiotic outgrowth and bacterial transcription. Because persisting bacteria remain associated with an epithelium whose cytokine responses can be modified by UPEC [26], we also examined the accompanying epithelial inflammatory response. We show that loss of CDI reduces intracellular bacterial recovery after prolonged ampicillin exposure and is associated with transient differences in bacterial transcript abundance at antibiotic withdrawal. These findings extend the study of CDI-associated antibiotic persistence into a bladder epithelial infection model and identify CDI as a contributor to a host-associated survival phenotype relevant to recurrent UTI.

## Results

### Deletion of CDI reduces intracellular UPEC survival during antibiotic exposure

Previous work demonstrated that contact-dependent inhibition promotes the formation of antibiotic-tolerant persister cells in bacterial populations, including UPEC 536 [22]. However, whether CDI contributes to UPEC survival during infection of bladder epithelial cells, where bacteria experience the intracellular host environment and antibiotic exposure, remains unknown. We therefore examined the contribution of CDI to intracellular UPEC survival during prolonged antibiotic exposure using a T24 bladder epithelial cell infection model.

Following infection, high concentration ampicillin treatment (100 x MIC), and 48 h of reduced ampicillin exposure (10 x MIC), viable bacteria were recovered from T24 cells infected with either UPEC 536 wild type (WT) or the CDI-deficient strain (ΔCDI). Intracellular bacterial recovery was consistently lower for ΔCDI than for WT across three independent infection experiments (Fig 1A). Analysis of CFU values confirmed a significant reduction in bacterial recovery following deletion of the CDI locus (paired two-tailed *t*-test, *p =* 0.048).

**Fig 1.**
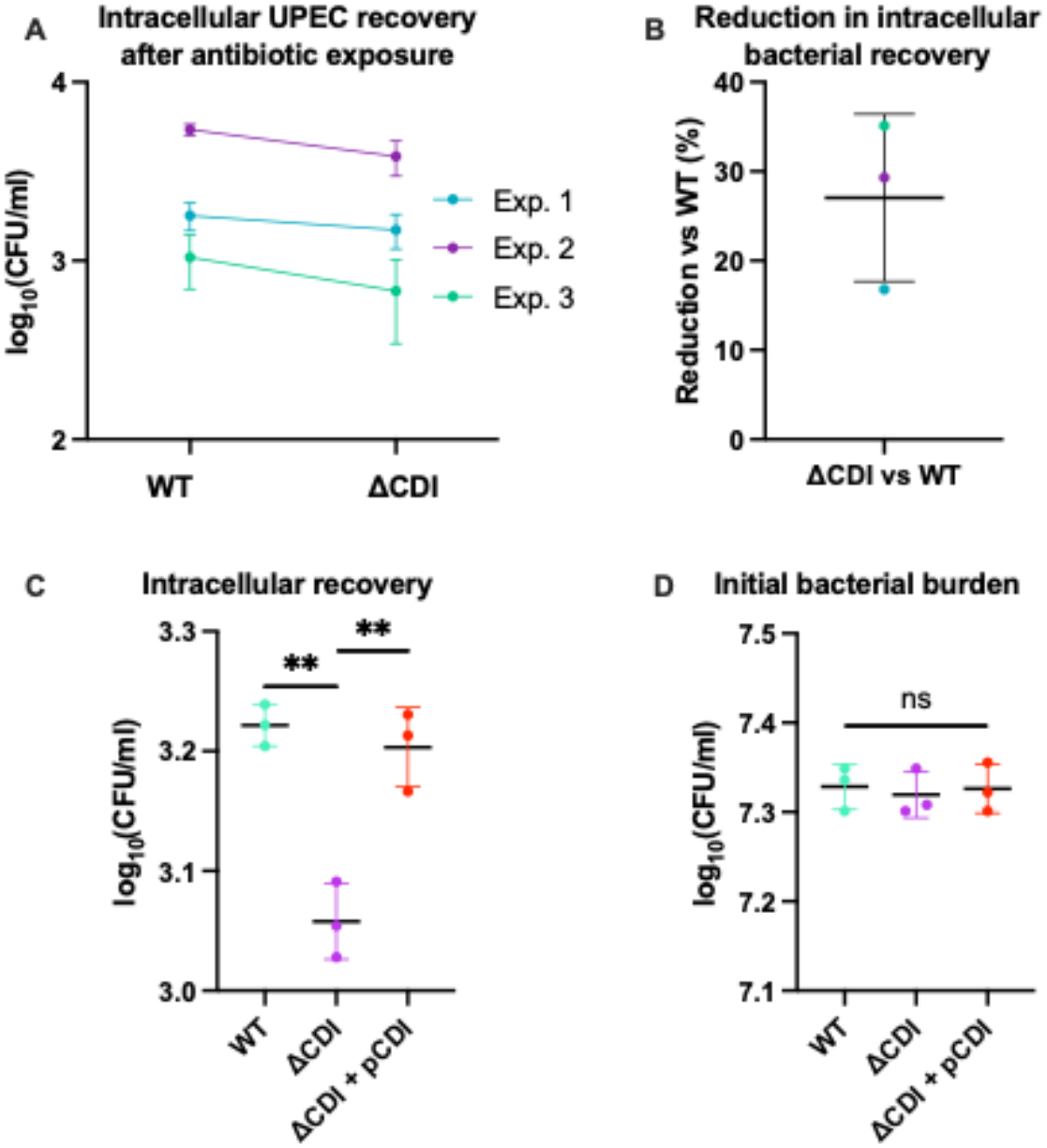
CDI contributes to intracellular UPEC survival during prolonged antibiotic exposure. **A.** T24 bladder epithelial cells were infected with UPEC 536 wild type (WT) or the CDI-deficient strain (ΔCDI), treated with high concentration of ampicillin (100 x MIC) and maintained for 48 h with lowered ampicillin exposure (10 x MIC). Afterwards, intracellular bacteria were recovered following host-cell lysis and quantified by CFU enumeration. Each connected pair represents one independent infection experiment performed in parallel for WT and ΔCDI. Points represent the mean of three replicate inserts and error bars indicate SD. CFU values were log_10_-transformed before statistical analysis. WT and ΔCDI were compared using a paired two-tailed t-test (n = 3 independent experiments; *p =* 0.048). **B.** Reduction in intracellular bacterial recovery of ΔCDI relative to the corresponding WT population in each independent experiment, calculated as (1 - CFU_ΔCDI_/CFU_WT_)×100%. Individual points represent independent infection experiments; the horizontal line indicates the mean and error bars indicate SD. **C.** Intracellular bacterial recovery was assessed in T24 bladder epithelial cells infected with WT, ΔCDI, or the complemented strain (ΔCDI + pCDI) after 48 h of prolonged ampicillin exposure. **D.** Initial cell-associated bacterial burden in T24 monolayers before ampicillin treatment. Viable cell-associated bacteria were quantified at the end of the 3-h infection period in monolayers infected with UPEC 536 WT, ΔCDI, or the complemented strain (ΔCDI + pCDI). For panels C and D - each point represents the log_10_-transformed mean CFU/mL from an individual insert, with technical plating triplicates averaged before transformation. Horizontal lines and error bars indicate mean ± SD of the log_10_-transformed values from three independently infected inserts per strain. Statistical comparisons were performed on log_10_-transformed values using ordinary one-way ANOVA followed by Tukey’s multiple comparisons test (** - p < 0.01). The line labeled “ns” denotes the nonsignificant overall ANOVA result (*p* = 0.9055).

Across individual experiments, deletion of the CDI locus reduced intracellular bacterial recovery relative to WT by 16.8-35.1%, with an average reduction of approximately 27% (Fig 1B). Plasmid-based complementation partially restored intracellular bacterial recovery toward WT levels, with no significant difference observed between the complemented and WT strains (Fig 1C). To assess whether the lower recovery of ΔCDI after ampicillin exposure could reflect a lower initial bacterial burden, we quantified viable bacteria associated with bladder epithelial cells at the end of the 3-h infection period, before ampicillin treatment. We detected no significant differences among the three strains at this stage of the experimental workflow (Fig 1D). Together, these results demonstrate that CDI contributes to UPEC survival within bladder epithelial cells during prolonged antibiotic exposure.

To determine whether the reduced intracellular recovery of ΔCDI could be explained by differences in planktonic growth kinetics, we compared UPEC 536 WT, ΔCDI, and the complemented strain under standard culture conditions. All three strains showed similar growth kinetics over the 10-h observation period (Fig S1A). The mean area under the growth curve was comparable among WT, ΔCDI, and the complemented strain (4.069 ± 0.316, 4.075 ± 0.306, and 4.097 ± 0.326 ΔOD_600_×h, respectively; *p =* 0.987). Corresponding exponential-phase growth rates were likewise similar (1.571 ± 0.056, 1.611 ± 0.042, and 1.664 ± 0.073 h⁻¹, respectively) with no significant difference among strains (*p =* 0.064). Ampicillin susceptibility was identical, with an MIC of 6 mg/L for all three strains under the tested culture conditions (Fig S1B). Moreover, bacteria recovered following lysis of infected T24 monolayers formed colonies on antibiotic-free agar but did not form colonies on agar containing ampicillin at the MIC (6 mg/L) after 20 h of incubation, providing no evidence of stable ampicillin resistance under the tested conditions. In addition, exposure of T24 cells to 600 or 1200 mg/L ampicillin (100× or 200× MIC, respectively) for 24 h did not significantly reduce cell viability assessed by MTT assay relative to untreated controls (Fig S2). Together, these controls indicate that the reduced intracellular recovery of ΔCDI was not associated with altered planktonic growth kinetics or increased susceptibility to ampicillin, while the high-dose ampicillin treatment used to eliminate extracellular bacteria did not have a detectable negative effect on host cell viability under the tested conditions.

### Intracellular UPEC survivors resume growth following antibiotic withdrawal

Having established that a population of intracellular UPEC remained viable following prolonged antibiotic exposure, we next asked whether these surviving bacteria retained the capacity to reactivate and regrow after removal of antibiotic pressure within a monolayer of epithelial cells.

To monitor post-antibiotic reactivation, UPEC 536 carrying a dual-fluorescence reporter plasmid with constitutively expressed red fluorescent protein (RFP) and arabinose-inducible green fluorescent protein (GFP) (pGRFDual; Fig S5) was followed after ampicillin withdrawal using epifluorescent inverted microscopy. RFP was used to visualize the bacterial population retained within host cells after ampicillin treatment, whereas induction of GFP provided a readout of renewed reporter expression in surviving bacteria. Following prolonged antibiotic exposure, RFP-positive bacteria remained detectable within T24 cells. After β-lactamase assisted antibiotic withdrawal and arabinose induction, GFP-positive bacteria emerged within the RFP-positive population, indicating that intracellular survivors retained the capacity to resume gene expression following removal of antibiotic pressure. A comparable fluorescence pattern was also observed for the ΔCDI strain. At 18 h after ampicillin withdrawal, the same T24 bladder epithelial monolayer contained regions with RFP-positive UPEC and little or no detectable GFP alongside regions containing numerous GFP-positive and RFP-positive bacteria, consistent with heterogeneous reactivation of intracellular survivors in individual cells of a monolayer (Fig 2).

**Fig 2.**
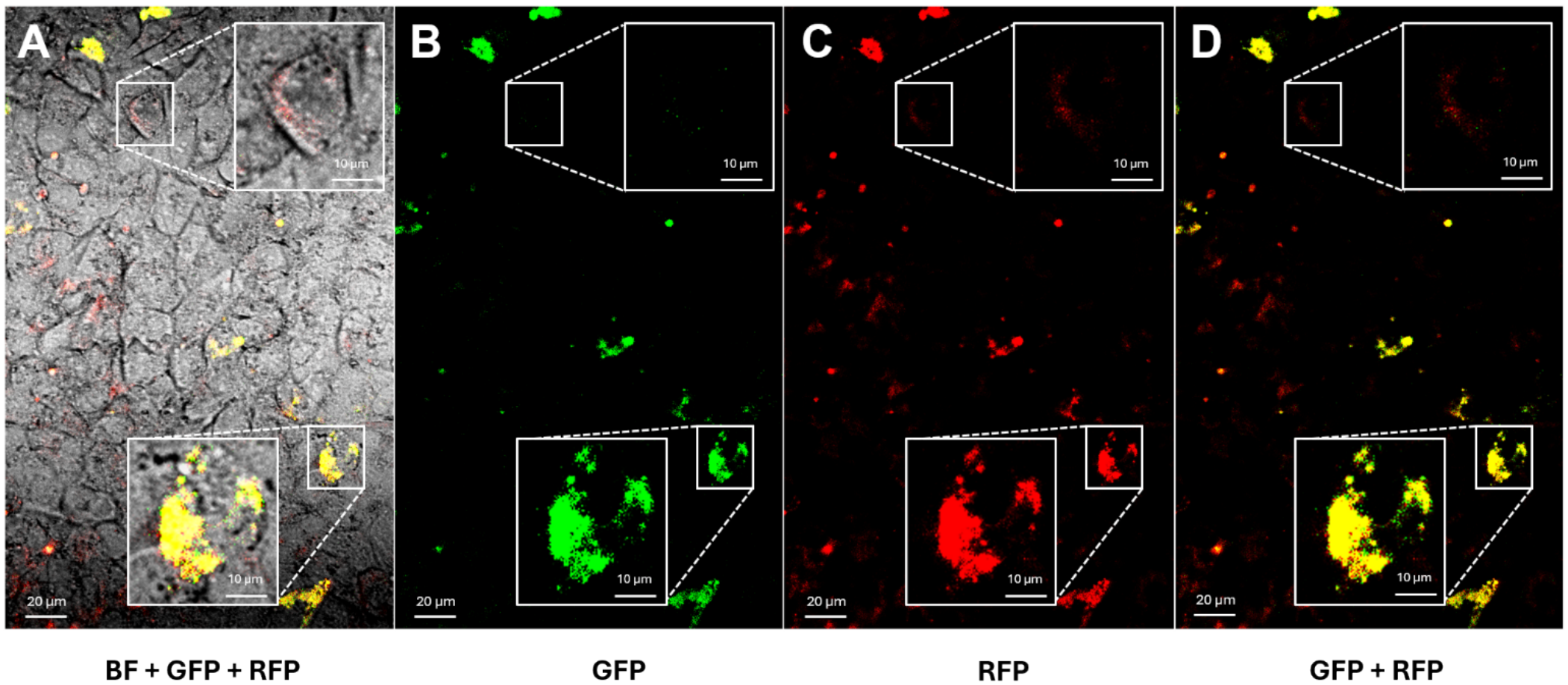
Representative fluorescence microscopy images of UPEC 536 carrying the dual-fluorescence reporter plasmid pGRFDual, illustrating bacterial intracellular survival after infection and subsequent regrowth from a T24 bladder epithelial cell monolayer. Following infection and prolonged ampicillin exposure, T24 cells were transferred to imaging dishes and maintained for an additional 48 h under continued antibiotic pressure before ampicillin withdrawal. Images were acquired 18 h after β-lactamase-assisted antibiotic withdrawal. Constitutively expressed RFP was used to visualize reporter-bearing UPEC that remained intracellular after infection, whereas GFP fluorescence reflected renewed expression from the arabinose-inducible reporter during post-antibiotic recovery. Images were acquired in living cells without fixation or additional fluorescent staining. **(A)** Grayscale image of the T24 monolayer overlaid with GFP and RFP fluorescence. **(B)** GFP fluorescence (green). **(C)** RFP fluorescence (red). **(D)** Merged GFP and RFP channels, with overlapping signals as yellow.

### Intracellular UPEC survivors exhibit heterogeneous post-antibiotic outgrowth dynamics

Next, we examined the timing of growth resumption after removal of antibiotic pressure. T24 cells carrying intracellular WT UPEC 536 were transferred to 96-well plates and maintained under continued ampicillin exposure for an additional 48 h before antibiotic withdrawal. Following ampicillin removal, bacterial outgrowth was monitored for 72 h. Individual wells differed markedly in reactivation dynamics, with detectable bacterial outgrowth occurring from approximately 10-12 h to more than 40 h after antibiotic removal, whereas some wells showed no detectable outgrowth during the observation period (Fig 3A). In a representative reactivating well, the increase in OD_600_ was accompanied by progressive increases in both constitutive RFP and arabinose-inducible GFP fluorescence, confirming that the observed increase reflected bacterial outgrowth and renewed reporter expression (Fig 3B). These observations demonstrate that intracellular UPEC surviving prolonged antibiotic exposure retain the capacity to resume growth after removal of antibiotic pressure and reveal marked heterogeneity in the timing of post-antibiotic reactivation.

**Fig 3.**
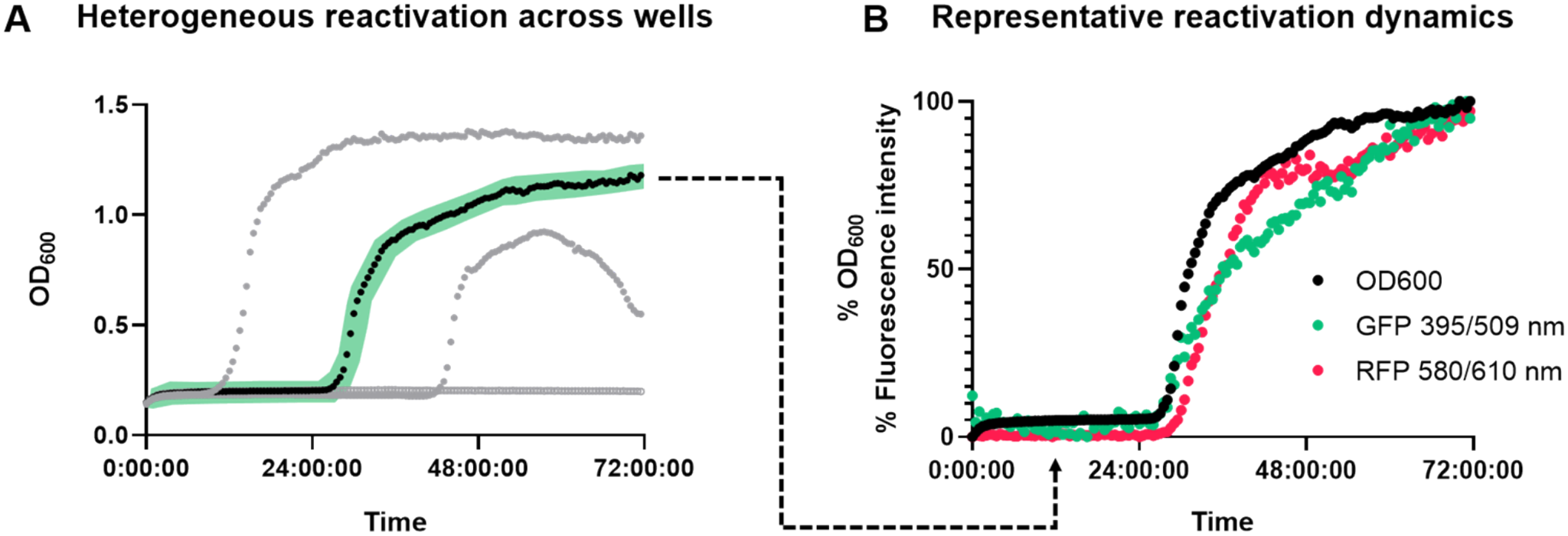
WT UPEC 536 displays heterogeneous post-antibiotic reactivation following antibiotic withdrawal. **(A)** Representative individual wells illustrating distinct post-antibiotic reactivation dynamics during 72 h of observation. Following prolonged antibiotic exposure in the Transwell model, T24 cells carrying intracellular WT UPEC 536 were transferred to 96-well plates and maintained for an additional 48 h in medium containing ampicillin at 10× MIC. Ampicillin was then removed, and bacterial outgrowth was monitored by OD_600_ for 72 h. Curves were selected to illustrate early, intermediate, delayed, and undetectable outgrowth within the observation period. **(B)** OD_600_, constitutive RFP fluorescence, and arabinose-induced GFP fluorescence recorded from the same well highlighted in panel A. Signals were normalized (%max) to facilitate comparison of their temporal dynamics.

We also asked whether the presence of CDI might affect the time it takes for bacteria to regrow from host cells in our experimental setup. In a separate 48-h post-antibiotic reactivation assay outgrowth from T24 bladder epithelial cells was detected in 42 of 48 wells (87.5%), with 21 of 24 wells showing outgrowth for each strain (WT UPEC 536 and ΔCDI). The time to detectable outgrowth ranged from 11.2 to 46.0 h after ampicillin withdrawal (median 17.6 h, interquartile range 15.4-24.5 h). Substantial variation was evident even among wells derived from the same insert. For example, for one WT insert, outgrowth was detected between 13.0 and 46.0 h (Fig S3A). Nevertheless, comparison of the three insert-level medians per strain showed no statistically significant difference in outgrowth timing (p = 0.185).

The distributions of times to detectable outgrowth overlapped between WT and ΔCDI, with the highest frequency in the 15-20 h interval after ampicillin withdrawal for both strains (Fig S3B). Of the 42 wells with detectable outgrowth, 26 (61.9%) showed outgrowth within 20 h and six (14.3%) after 30 h. The complete set of outgrowth curves from the recovery plate is presented in Fig S4AB. The heatmap further illustrates the heterogeneity in outgrowth timing across individual wells, with no apparent spatial pattern associated with well position on the plate (Fig S4C). Increases in both RFP and GFP fluorescence confirmed outgrowth in all the reactivating wells, consistent with the microscopy observations and supporting the attribution of the OD_600_ increase to outgrowth of reporter-bearing UPEC. In the growth controls, both strains grew in the recovery medium in the presence of T24 cells, with growth detected between 6.6 and 8.6 h after inoculation across all six control wells (Fig S4D).

### WT and ΔCDI UPEC display distinct transcriptional states in the bladder epithelial environment during the transition from antibiotic exposure to reactivation

To determine whether the CDI-dependent survival phenotype was accompanied by differences in bacterial transcription, we quantified *murA*, *ftsZ*, *rpoD*, and *lon* transcripts in total RNA isolated from infected T24 monolayers at 0, 4, 8, and 24 h following antibiotic withdrawal. Transcript levels were normalized to bacterial 16S rRNA.

The most pronounced differences between WT and ΔCDI were observed immediately after antibiotic withdrawal. At 0 h, WT UPEC displayed approximately 61-fold higher *murA* transcript levels than ΔCDI (Fig 4A) and approximately 14-fold higher *ftsZ* levels (Fig 4B). Similarly, *rpoD* and *lon* transcript levels were approximately 8- and 17-fold higher, respectively, in WT than in ΔCDI (Fig 4C, D). All four WT-ΔCDI differences remained significant after Holm-Šídák correction (adjusted P < 0.001), and significant strain × time interactions were detected for each transcript examined (P ≤ 0.002).

**Fig 4.**
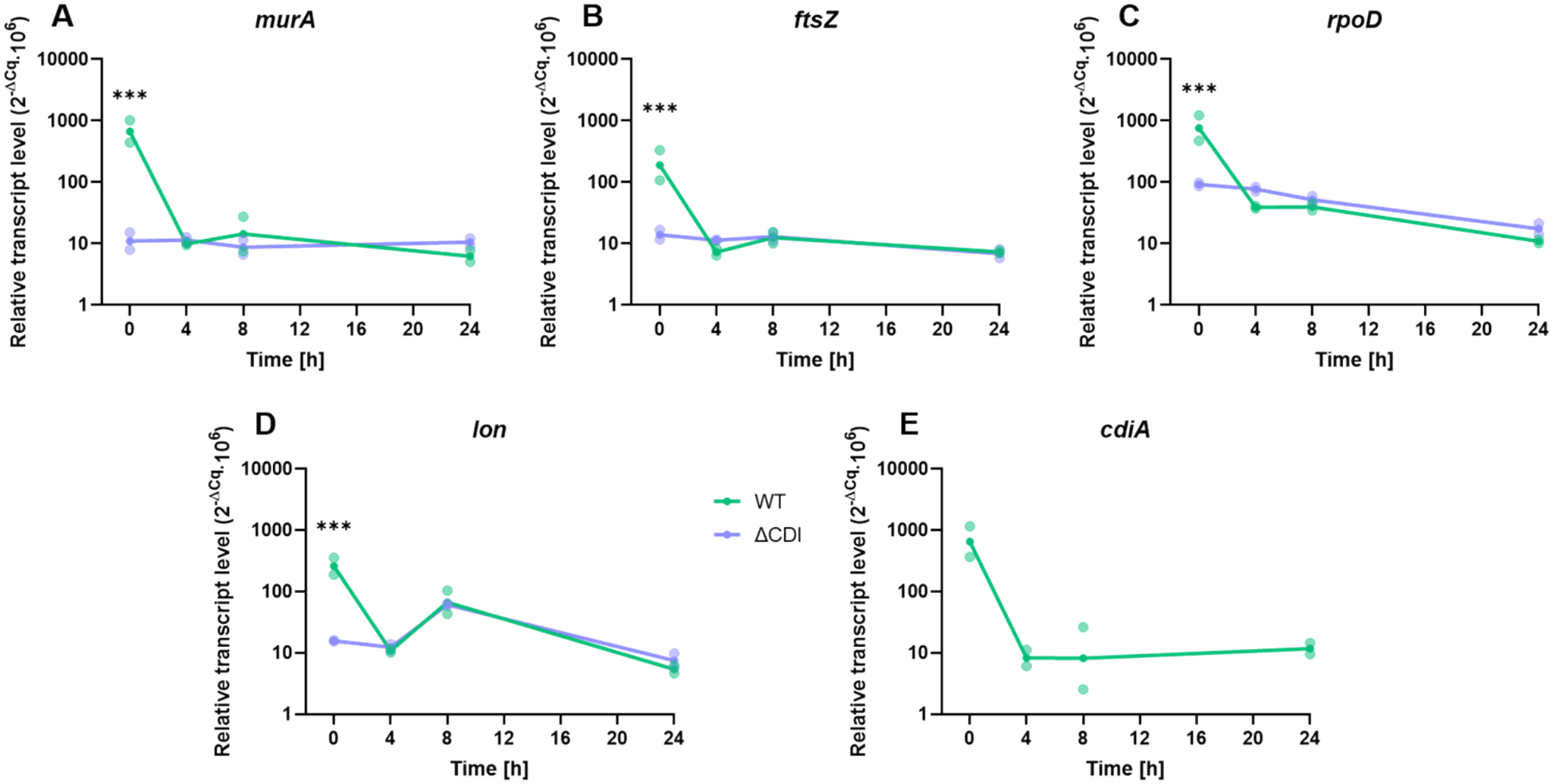
WT and ΔCDI UPEC display distinct transcriptional dynamics within the bladder epithelial environment following antibiotic withdrawal. T24 bladder epithelial monolayers were infected with UPEC 536 WT or the isogenic ΔCDI strain, and total RNA was isolated at 0, 4, 8, and 24 h following antibiotic withdrawal. Relative transcript levels of *murA* (A), *ftsZ* (B), *rpoD* (C), and *lon* (D) were quantified by RT-qPCR and normalized to bacterial 16S rRNA. *cdiA* transcript levels were determined in WT UPEC only (E). Data are presented as 2^-ΔCq^×10^6^. Individual points represent independent biological experiments; lines connect geometric means at each time point. Statistical analyses were performed on ΔCq values using two-way ANOVA, followed by planned comparisons between WT and ΔCDI at individual time points with Holm-Šídák correction for multiple comparisons within each gene. Asterisks indicate significant WT-ΔCDI differences at the indicated time point (***p < 0.001, adjusted).

These marked differences were transient. By 4 h after antibiotic withdrawal, WT and ΔCDI transcript levels had largely converged, with no significant strain-associated differences remaining for *murA*, *ftsZ*, *rpoD*, or *lon* after correction for multiple comparisons (Fig 4A-D). No significant WT-ΔCDI differences were detected at 8 or 24 h. The individual transcripts nevertheless showed distinct temporal trajectories; notably, *lon* increased transiently at 8 h in both strains before declining again by 24 h (Fig 4D). Thus, the strongest transcriptional distinction between WT and ΔCDI was observed at the end of prolonged antibiotic exposure and rapidly diminished during the post-antibiotic period.

In WT UPEC, *cdiA* showed a similarly pronounced temporal pattern (Fig 4E). Normalized *cdiA* transcript levels were highest at 0 h and decreased approximately 56- to 80-fold over the subsequent 4-24 h period. Consistent with this marked change, an overall effect of time on *cdiA* transcript levels was detected (*p =* 0.049). Together, these results place the strongest CDI-associated transcriptional differences at the transition from prolonged antibiotic exposure to post-antibiotic recovery.

### CDI deletion is associated with reduced apical IL-8 concentration but not IL-6 concentration at the end of ampicillin exposure

Bladder epithelial cells contribute to the innate response to UPEC through the release of pro-inflammatory mediators, including IL-6 and IL-8. We therefore examined epithelial cytokine responses at the end of ampicillin exposure and after antibiotic withdrawal. At the end of prolonged ampicillin exposure, T24 monolayers infected with either WT or ΔCDI UPEC 536 showed elevated IL-6 and IL-8 concentrations in both compartments compared with mock-infected controls. IL-6 showed a similar response to both strains. Apical IL-6 concentrations were 18.7 and 20.0 times the corresponding mock level after WT and ΔCDI infection, respectively, and basolateral concentrations were 14.9 and 16.4 times the mock level. The comparisons between strains were nonsignificant in both compartments (Fig 5A and 5B).

**Fig 5.**
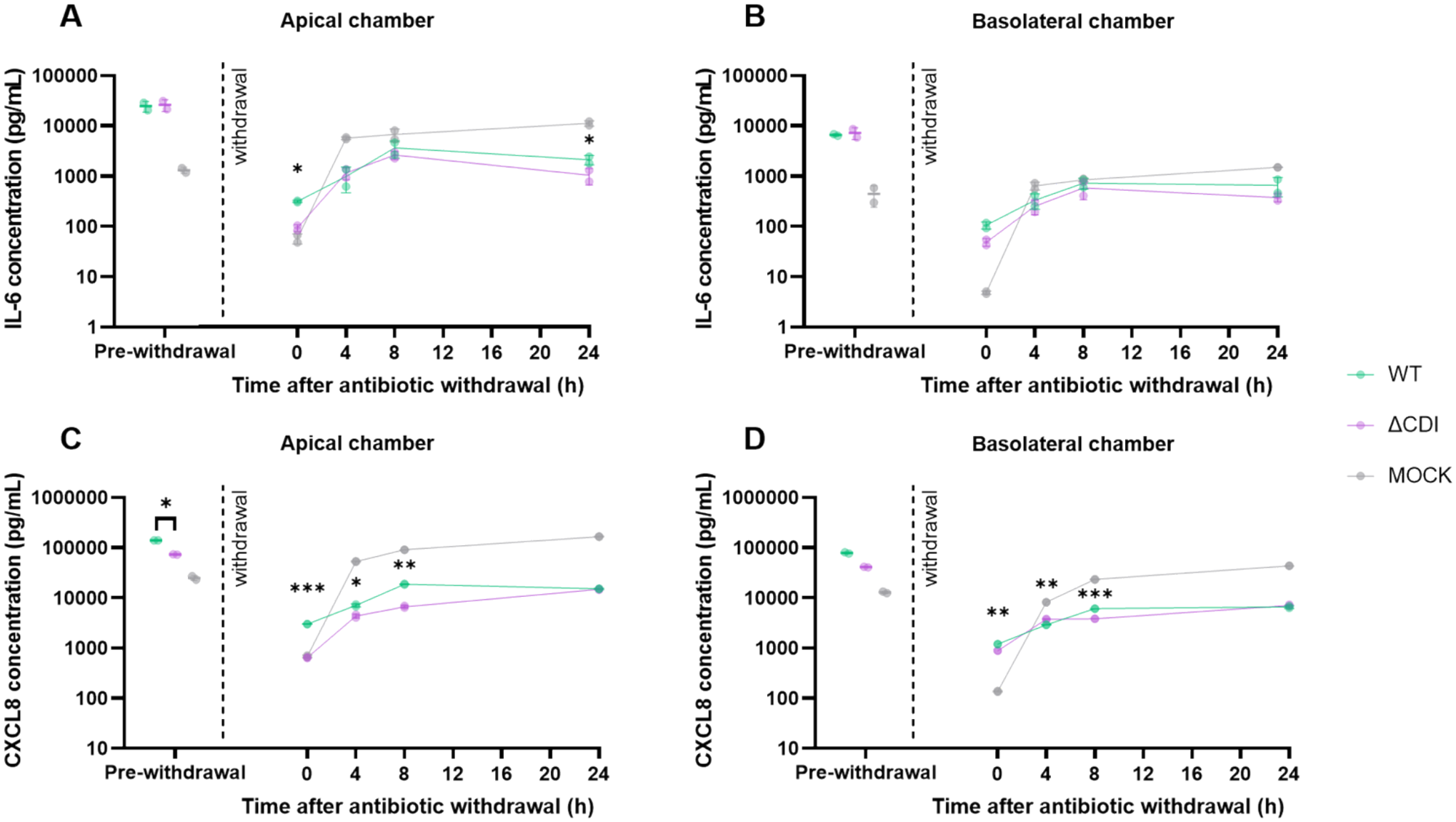
Compartment-specific IL-6 and IL-8 responses of T24 monolayers during prolonged antibiotic exposure and following antibiotic withdrawal. Concentrations of IL-6 (**A, B**) and CXCL8 (**C, D**) in apical (**A, C**) and basolateral (**B, D**) culture media from T24 monolayers infected with WT or ΔCDI UPEC 536 or subjected to mock infection. Cytokine concentrations were determined after 48 h of prolonged ampicillin exposure (pre-withdrawal), immediately after antibiotic withdrawal and medium exchange (0 h - post-exchange baseline), and after 4, 8, and 24 h. The dashed vertical line separates the pre-withdrawal endpoint from the post-antibiotic sampling period. Lines connect mean cytokine concentrations across post-withdrawal sampling times. Data are presented as mean ± SD from two independent biological experiments, with individual biological replicates shown. Each time point represents a separate monolayer, and technical ELISA triplicates were averaged before analysis. For each cytokine, compartment, and sampling point, log₁₀-transformed concentrations were analyzed by two-way ANOVA with treatment as the factor of interest and biological experiment as a blocking factor, followed by Tukey’s HSD test for pairwise comparisons among treatment groups. Asterisks indicate significant differences between WT and ΔCDI at the indicated sampling points (* *p* < 0.05, ** p < 0.01, *** p < 0.001, adjusted).

The strongest strain-associated difference was in apical IL-8. WT-infected monolayers accumulated 5.6 times the mock concentration, compared with 2.9 times the mock concentration after ΔCDI infection (*p* = 0.020 for WT vs ΔCDI). Basolateral IL-8 followed the same ordering, reaching 6.7 and 3.5 times the mock level after WT and ΔCDI infection, respectively, with a nonsignificant difference between strains (*p* = 0.062). Both strains therefore elicited an IL-8 response, with a stronger apical response after WT infection at the end of exposure (Fig 5C and 5D).

### Presence of intracellular UPEC alters the temporal dynamics of epithelial cytokine responses following antibiotic withdrawal

Following antibiotic withdrawal, changes in extracellular IL-6 and IL-8 concentrations were examined over the subsequent 24 h (Fig 5) alongside the expression of their corresponding genes, *IL6* and *CXCL8* (Fig 6).

**Fig 6.**
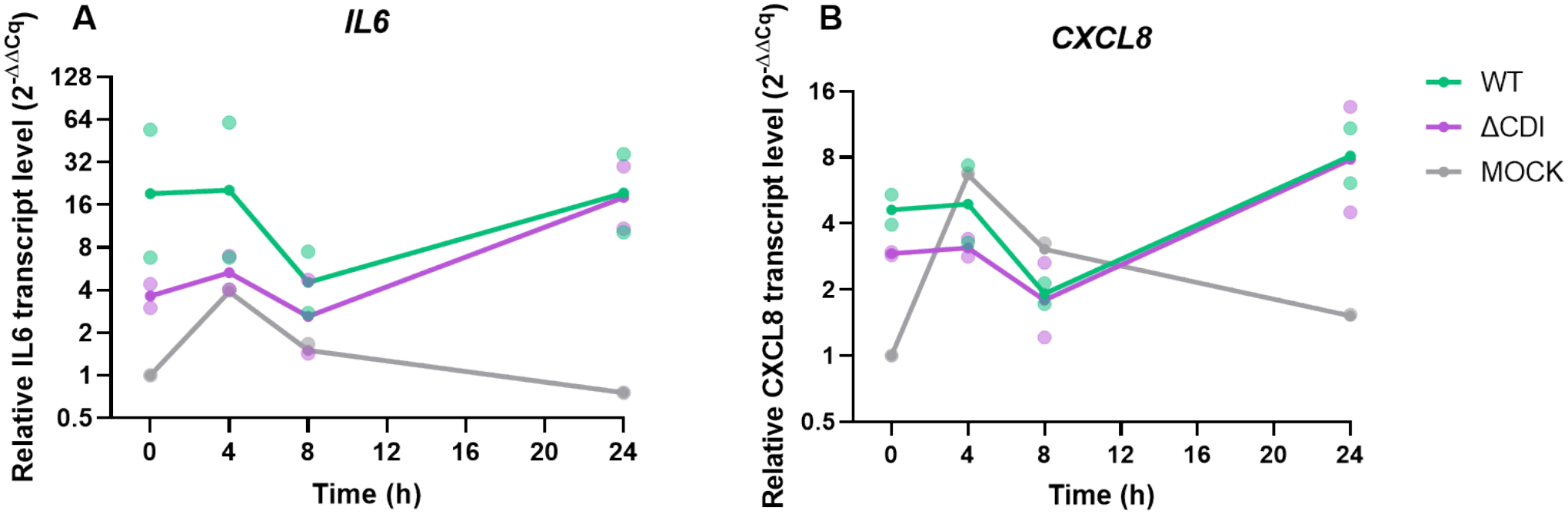
Temporal changes in epithelial *IL6* and *CXCL8* expression following antibiotic withdrawal. Relative expression of *IL6* (A) and *CXCL8* (B) in T24 monolayers previously infected with UPEC 536 WT or ΔCDI or subjected to mock infection was determined at 0, 4, 8, and 24 h following antibiotic withdrawal and medium replacement. Transcript levels were normalized to *ACTB* and expressed as 2^−ΔΔCq using the corresponding mock-infected sample at 0 h from each independent experiment as the calibrator. Individual points represent independent biological experiments, with technical qPCR duplicates averaged before analysis; central values indicate geometric means.

Immediately after medium replacement at the beginning of the post-antibiotic phase (0 h), the elevated cytokine concentrations were particularly evident in the basolateral compartment. Here, IL-6 concentrations were approximately 20- and 9-fold higher than in mock-infected controls following WT and ΔCDI infection, respectively, while IL-8 concentrations were approximately 8- and 6-fold higher. In the apical compartment, both cytokines were elevated following WT infection (approximately 5-fold for IL-6 and 4-fold for IL-8), whereas concentrations following ΔCDI infection did not differ significantly from those in mock-infected controls. These protein-level observations were accompanied by higher transcript abundance of both cytokine genes in previously infected monolayers relative to mock-infected epithelial monolayers (*IL6* - approx. 19.2-fold higher for WT infection and 3.6-fold higher for ΔCDI; *CXCL8* – approx. 4.6-fold higher for WT infection and 2.9-fold higher for ΔCDI). Although IL-6 and IL-8 concentrations showed differences between WT and ΔCDI infection at this stage, a similarly statistically significant distinction between the two strains was not evident at the transcript level.

During the first 4 h following medium replacement, extracellular concentrations of both cytokines increased in all experimental groups, although their accumulation was considerably greater in mock-infected monolayers. This was particularly evident for IL-8, whose concentrations in mock-infected controls increased approximately 68-fold apically and 53-fold basolaterally, compared with 2.3-6.4-fold increases in previously infected monolayers. Consequently, despite the initially elevated IL-8 concentrations associated with prior infection, apical concentrations following WT and ΔCDI infection reached only approximately 14% and 9% of the corresponding mock levels, respectively. A similar reversal was observed for IL-6, with apical concentrations in previously infected monolayers representing approximately 18% (WT) and 21% (ΔCDI) of the mock level at 4 h.

The pronounced accumulation of IL-8 in mock-infected monolayers during this initial period was accompanied by an approximately 6.7-fold increase in *CXCL8* transcript abundance. In contrast, *CXCL8* transcript levels remained largely unchanged in both infection groups, consistent with their comparatively limited extracellular IL-8 accumulation. A different relationship was observed for IL-6. Despite lower extracellular IL-6 concentrations relative to mock-infected controls at 4 h, *IL6* transcript abundance remained higher following both WT and ΔCDI infection, particularly in the former, where it exceeded the corresponding mock level by approximately 5.2-fold.

By 8 h, extracellular concentrations of both cytokines had increased further, although their relationship with mock-infected controls differed. IL-8 concentrations remained significantly lower in previously infected monolayers in both epithelial compartments, whereas no significant differences in IL-6 concentrations were detected among treatments. At the transcript level, *CXCL8* abundance remained lower than in time-matched mock-infected controls, while *IL6* abundance remained higher. Thus, whereas the early differences in extracellular IL-8 accumulation between infected and mock-infected monolayers broadly reflected the differences observed in *CXCL8* transcript abundance, the relationship between IL-6 concentrations and *IL6* expression was less evident.

During the subsequent 8-24 h period, the extracellular cytokine profiles diverged further. In mock-infected monolayers, concentrations of both cytokines continued to increase in both epithelial compartments. In contrast, IL-6 concentrations decreased in both infection groups, while IL-8 accumulation remained substantially lower than in mock-infected controls, with the earlier strain-associated differences no longer detectable at 24 h. At this time point, IL-8 concentrations were approximately 10-fold lower apically and 6-fold lower basolaterally following infection with either strain. Apical IL-6 concentrations were approximately 5- and 10-fold lower following WT and ΔCDI infection, respectively, whereas the corresponding basolateral differences did not reach statistical significance.

Interestingly, these low extracellular cytokine concentrations at 24 h were accompanied by substantially higher relative transcript abundance of their corresponding genes. *IL6* transcript levels were approximately 24-26-fold higher in previously infected monolayers than in time-matched mock-infected controls, while *CXCL8* transcript levels were approximately fivefold higher, although the latter differences narrowly failed to reach statistical significance after adjustment for multiple comparisons (*P* = 0.051-0.053). Across the post-antibiotic period, a significant overall effect of prior infection was observed for *IL6* expression (*P* < 0.001), whereas the changing relationship between *CXCL8* expression in previously infected and mock-infected monolayers was supported by a significant treatment-by-time interaction (*P* < 0.001).

Together, these results show that the presence of a UPEC population surviving intracellularly was associated with changes in extracellular cytokine accumulation and epithelial gene expression after antibiotic withdrawal. Moreover, our data indicate that the two epithelial inflammatory genes followed distinct post-antibiotic transcriptional patterns. During the early post-antibiotic period, previously infected monolayers exhibited a considerably smaller increase in extracellular cytokine concentrations than mock-infected controls. As the post-antibiotic phase progressed, differences in cytokine accumulation became increasingly apparent despite relatively high transcript levels of the corresponding genes in previously infected monolayers. Furthermore, the strain-associated changes observed at the protein level, particularly for IL-8, were not accompanied by comparably pronounced differences in cytokine gene expression.

## Discussion

This study extends biological role of contact-dependent inhibition in antibiotic persistence from bacterial cultures to the bladder epithelial environment, identifying CDI as a contributor to UPEC survival during prolonged antibiotic exposure within bladder epithelial cells. Ghosh et al. previously demonstrated that CDI can generate antibiotic-tolerant persister cells and showed specifically in UPEC 536 that removal of the CdiA toxin-immunity module reduced survival after ciprofloxacin and cefotaxime treatment by approximately 50% [22]. In our epithelial infection model, loss of CDI similarly produced a reproducible survival disadvantage, reducing intracellular bacterial recovery by approximately 27% after prolonged ampicillin exposure. We directly tested whether the reduced intracellular recovery of ΔCDI could be attributed to a general fitness defect, altered intrinsic ampicillin susceptibility, or the selection of stably resistant bacteria during prolonged antibiotic exposure. WT, ΔCDI, and complemented UPEC displayed comparable planktonic growth kinetics and identical ampicillin MICs, while bacteria recovered from infected T24 monolayers after antibiotic treatment failed to grow on agar containing ampicillin at the MIC. Initial cell-associated CFU were similar among strains. These controls therefore exclude baseline growth and susceptibility differences as explanations for the intracellular phenotype and provide no evidence that survival resulted from the emergence of stable ampicillin resistance. The CDI-associated advantage observed in the intracellular setting was smaller than that reported by Ghosh et al. during direct antibiotic challenge of bacterial cultures [22]. Various experimental settings, use of different antibiotics and exposure conditions limit the interpretation of the difference in the magnitude of the effect. Nevertheless, the direction of this effect agrees with culture-based findings in UPEC 536 and extends the evidence for a contribution of CDI to bacterial survival to an infection model where host and pathogen interact directly. Another possible explanation could be that intracellular survival is shaped by multiple overlapping bacterial and host-dependent mechanisms. This interpretation is consistent with growing evidence that persister cells can arise through distinct upstream mechanisms, including spontaneous variation, host- or stress-triggered responses and antibiotic-induced pathways, while converging on related physiological states characterized by growth restriction and reduced susceptibility to antibiotic killing [10,27,28]. However, growth restriction is not a universal characteristic of bacteria entering a persister state, as recent single-cell observations in UPEC have challenged the assumption that pre-existing growth arrest is required for survival during ampicillin exposure [29].

Intracellular UPEC populations can persist within the bladder epithelium after the acute phase of infection [30] and provide a reservoir from which bacteria may subsequently re-emerge [3], while intracellular localization can substantially reduce the efficacy of otherwise active antibiotics [6]. Recent observations in a murine UTI model further demonstrate that the replicative state of UPEC varies across anatomical sites, emphasizing the physiological diversity of bacterial populations during infection [9]. Importantly, non-dividing bacteria remained recoverable even after disruption of the urothelial barrier and subsequent antibiotic exposure, suggesting that protection conferred by host tissue alone cannot fully explain bacterial survival in the bladder. The size and physiological state of the bacterial population that survives within this niche may therefore be key determinants of whether infection is completely eradicated or a residual population is retained.

Our findings extend the current mechanistic view of intracellular UPEC survival. Previously described mechanisms have largely focused on interactions between UPEC and the host cell: Rab35-dependent trafficking promotes intracellular survival by supporting iron acquisition and limiting delivery to degradative compartments [31], whereas HlyA can impair acidification of bacteria-containing lysosomal compartments [32]. CDI introduces a conceptually different component because its established activity depends on direct interactions between bacterial cells and can generate growth arrest and physiological heterogeneity within a population [19]. Such activity could be particularly relevant in densely populated intracellular UPEC communities, which can contain thousands of clonally expanding bacteria [23]. This spatial organization could provide conditions permissive for contact-dependent interactions. Although our experiments do not establish that CDI-mediated cell-cell intoxication occurs within epithelial cells, the survival phenotype observed here links a contact-dependent bacterial interaction system to persistence under antibiotic pressure in an epithelial infection model. This raises the possibility that intracellular persistence is shaped not only by bacterial adaptation to the host environment, but also by interactions occurring within the bacterial population itself.

The second major observation made possible by our model was the pronounced heterogeneity of bacterial recovery after antibiotic withdrawal. Detectable outgrowth occurred after widely differing lag periods, whereas some populations remained below the detection threshold throughout the 72-h observation period. In wells without detectable outgrowth, bacterial death could not be distinguished from prolonged growth arrest or delayed recovery beyond the observation window. This distinction is particularly relevant in UPEC, for which quiescence and antibiotic persistence have been described as overlapping but distinct phenomena [12].

After ampicillin withdrawal, the time to detectable outgrowth varied widely among previously infected cell populations reseeded into separate wells. A closely related pattern was reported in a human bladder-on-chip model. Sharma et al. found that many bacteria remaining intact after ampicillin treatment failed to regrow, whereas only a subset resumed proliferation after washout and did so after variable lag periods, while rapid regrowth was strongly associated with intracellular localization. Intracellular bacterial communities could also survive approximately 40× MIC ampicillin and subsequently resume proliferation once antibiotic pressure was removed [17]. Similarly, recent mouse and human bladder organoid studies showed that epithelial-associated UPEC can act as a source of post-antibiotic regrowth and that interventions improving intracellular bacterial clearance reduce subsequent recovery [33]. Heterogeneity in bacterial physiology has also been documented in macrophage-associated UPEC populations, although the extent to which these observations translate to epithelial infection models remains unclear [16]. Moreover, this heterogeneity is not unique to UPEC. Intracellular *Salmonella* persisters have been shown to resume growth slowly and asynchronously following release from host-imposed growth restriction, resulting in a prolonged and heterogeneous contribution of the persister reservoir to infection relapse [13,34], while intracellular *P. aeruginosa* in bladder epithelial cells can follow divergent trajectories ranging from replication to prolonged survival without proliferation [35]. Similar patterns of heterogeneous antibiotic survival and subsequent bacterial outgrowth in urothelial infection models have recently been interpreted as being consistent with the presence of UPEC persister cells [11], although the relative contributions of phenotypic persistence and protection within the epithelial niche remain unresolved in our model. Notably, UPEC remained recoverable after passage of the infected epithelial-cell population, showing that a viable host-associated bacterial population can persist through epithelial-cell reseeding and retain the capacity for subsequent outgrowth, while host cells remain proliferative.

The transcriptional data indicate that WT and ΔCDI survivors enter the post-antibiotic period in markedly different transcriptional states. This distinction was strongest immediately after antibiotic withdrawal (0 h), immediately following prolonged ampicillin exposure, when WT bacteria displayed 8- to 61-fold higher relative transcript levels of *murA, ftsZ, rpoD,* and *lon* than ΔCDI. The magnitude, coordinated direction, and transient nature of these differences suggest that CDI is associated with the physiological state of the population emerging from prolonged antibiotic pressure rather than with a constitutive transcriptional difference between the strains. We therefore hypothesize that WT survivors are better poised to transition from antibiotic-induced growth restriction toward post-antibiotic recovery, whereas the ΔCDI population enters this transition in a comparatively more growth-restricted state. Importantly, antibiotic persistence is not necessarily associated with complete metabolic dormancy, and surviving bacterial populations may encompass distinct physiological states [11].

This interpretation is particularly intriguing for *lon* and *ftsZ*. In UPEC, *lon* is required for the feed-forward mechanism underlying CDI-mediated persister formation [22], while independent work has shown that *lon* also contributes to persister resuscitation through restoration of *ftsZ*-dependent cell division [36]. The substantially higher *lon* and *ftsZ* transcript levels observed in WT at the point of ampicillin removal may therefore reflect a population positioned at the transition between antibiotic-tolerant growth arrest and renewed proliferation. The concurrent increases in *murA* and *rpoD* are consistent with a broader shift toward functions associated with renewed biosynthetic and vegetative activity, given the essential role of *murA* in peptidoglycan synthesis and of *rpoD/σ70* in transcription during bacterial growth [37,38]. Such an interpretation is compatible with the heterogeneous recovery observed after antibiotic withdrawal, as single-cell studies have shown that antibiotic survivors differ markedly in both the timing and success of resuscitation and in the extent of residual antibiotic-induced damage [14]. Because these measurements represent bulk bacterial RNA, the observed transcriptional differences may reflect changes within individual cells, differences in the relative abundance of physiological subpopulations, or both. This distinction is particularly important given the context-dependent relationship between bacterial replication and antibiotic survival observed in murine UTI models [9] and recent evidence that pre-exposure growth rates do not reliably predict the survival of individual UPEC cells during ampicillin treatment [29]. Accordingly, transcript abundance alone cannot establish the replicative or dormant state of individual bacteria. Notably, relative *cdiA* transcript abundance was also highest immediately after ampicillin removal and declined markedly during subsequent recovery, placing expression of the CDI effector at the same transition at which the strongest WT-ΔCDI transcriptional differences were observed. Together, these findings support a working model in which CDI may influence not only the number of UPEC that survive prolonged antibiotic exposure, but also the physiological composition of the population present when antibiotic pressure is relieved.

Once CDI-dependent persistence is considered within an epithelial niche, the host response is not only an experimental background but becomes part of the biological context in which the phenotype is expressed. The importance of examining bacterial physiology together with the accompanying host response has recently been highlighted in the context of antibiotic tolerance and persistence during UTI [11]. The surviving bacterial population remains engaged with an epithelium capable of sensing and responding to infection [26], raising the question of whether the bacterial differences associated with CDI are accompanied by distinct host responses. In our model, however, the host response in the context of CDI was selective rather than uniformly pro-inflammatory: IL-8 showed the clearest WT-ΔCDI distinction at the protein level, whereas IL-6 did not display a comparable strain-dependent pattern, and neither *IL6* nor *CXCL8* transcript abundance showed a similarly clear overall separation between WT- and ΔCDI-infected monolayers. Thus, CDI status was associated more strongly with the magnitude and kinetics of extracellular cytokine accumulation than with a distinct epithelial transcriptional program.

This difference between the two cytokines is consistent with previous evidence that urothelial cytokine output is strongly shaped by bacterial phenotype. The UPEC-associated toxin CNF1 can enhance both IL-6 and IL-8 production in T24 cells [39], whereas disruption of *ampG, waaL,* or *alr* in UPEC increases urothelial secretion of both cytokines, demonstrating that bacterial determinants involved in envelope homeostasis and immune evasion can substantially alter the host response [40]. Conversely, cystitis isolates can actively attenuate urothelial cytokine signaling, including IL-6 responses in T24 cells and CXCL8/IL-8 secretion in urothelial cultures [26,41]. Against this background, CDI status emerges as an additional bacterial variable associated with host cytokine output, with its clearest signature observed for extracellular IL-8 rather than for the corresponding *CXCL8* transcriptional response. The transcriptional data further indicate that the post-antibiotic epithelial response remained dynamic rather than uniformly suppressed, with *IL6* remaining elevated and *CXCL8* changing substantially over time relative to mock-infected monolayers. The renewed increase in both transcripts at 24 h coincided with the onset of bacterial reactivation and reinfection, suggesting that recovering UPEC continued to reshape epithelial signaling during the transition out of antibiotic-induced suppression.

The experimental model defines the context in which these conclusions should be interpreted, but it also represents an important strength of the study. Differentiated human bladder organoids recapitulate urothelial stratification [33], and ex vivo murine urothelial sheets retain aspects of native tissue architecture and resident immune cell populations [42]. Our controlled and reproducible T24 insert-based monolayer system allowed bacterial exposure, prolonged antibiotic pressure, and subsequent recovery to be examined under tightly defined *in vitro* conditions, making it possible to resolve CDI-associated differences in intracellular survival and post-antibiotic behavior. At the same time, T24 monolayers do not reproduce the full differentiation, structural complexity or permeability barrier of native urothelium. More differentiated epithelial systems, microphysiological models and animal infection models therefore provide complementary next steps for determining whether the CDI-associated phenotype identified here is retained across models capturing different aspects of bladder physiology [17,33].

Together, our findings extend the biological role of CDI from persister formation in bacterial cultures to intracellular UPEC persistence within bladder epithelial cells. These observations broaden the significance of CDI beyond its established role in interbacterial competition and support its inclusion among the strategies that contribute to UPEC persistence within host epithelial cells under antibiotic pressure. Rather than acting as an isolated persistence mechanism, CDI appears to form part of a broader, context-dependent repertoire that influences both survival and the physiological state from which intracellular UPEC subsequently recover. Establishing whether this contribution is maintained in differentiated urothelium and *in vivo* will determine the extent to which CDI contributes to UPEC persistence during antibiotic-treated urinary tract infection.

## Materials and Methods

### Bacterial strains and culture conditions

Uropathogenic *E. coli* O6:K15:H31 strain (UPEC 536), an isogenic CDI-deficient mutant (ΔCDI), and the corresponding complemented strain were used in this study. Bacteria were routinely cultured in brain heart infusion (BHI) broth or on BHI agar plates at 37°C. Where required for plasmid maintenance, kanamycin was added at 50 µg/mL. The ΔCDI strain used in infection experiments carried no antibiotic-resistance selection marker, as the kanamycin-resistance cassette had been removed following mutant construction.

### Construction and validation of the CDI-deficient and complemented strains

The *cdiBAI* locus (Fig S6) of UPEC 536 was deleted by allelic exchange using the suicide vector pMP7, as previously described [43], with modifications. Briefly, genomic regions flanking *cdiBAI* and an FRT-flanked kanamycin resistance cassette (*aph*) were assembled into pMP7 by Gibson assembly. The resulting construct was transferred into UPEC 536 by β3914-mediated conjugation, followed by homologous recombination and CcdB-mediated counterselection. The *aph* cassette was subsequently excised using the Flp recombinase-expressing plasmid pCP20, yielding markerless *ΔcdiBAI* mutants. The deletion was confirmed by PCR and Sanger sequencing. Sequence excerpts are provided in Table S1.

For complementation, the *cdiBAI* locus was amplified from UPEC 536 genomic DNA as two overlapping fragments and assembled into plasmid pPD52. The resulting pPD52:*cdiBAI* (Fig S7) construct was introduced into the UPEC 536 *ΔcdiBAI* mutant by electroporation, and transformants were selected on LB agar containing chloramphenicol (20 µg/mL). The presence of the complementation construct was verified by PCR. All primers used are listed in Table S2.

### Construction of fluorescent reporter strains

A dual fluorescent reporter plasmid was constructed using pGLO as the backbone and pBBRKm-RFP as the source of the kanamycin-resistance and RFP reporter modules. The resulting 7,594-bp dual fluorescent reporter plasmid, designated as pGRFDual, retained the araPBAD-GFP module from the pGLO backbone, in which Cycle 3 GFP expression is induced by L-arabinose, together with two modules derived from pBBRKm-RFP: the constitutively expressed PlacI-mRFP1 reporter and the kanamycin-resistance cassette (*nptII*). The pGLO backbone and pBBRKm-RFP-derived insert were amplified by PCR using the primers listed in Table S2 and assembled using NEBuilder HiFi DNA Assembly (New England Biolabs, USA) according to the manufacturer’s instructions. The assembly reaction was transformed into chemically competent *E. coli* DH5α cells (Thermo Scientific, EC0111) according to the manufacturer’s instructions. Transformants were selected on agar containing 50 µg/mL kanamycin, and plasmid DNA was isolated using the QIAprep Spin Miniprep Kit (QIAGEN, cat. No. 27104) according to the manufacturer’s protocol. The resulting plasmid was verified by diagnostic PCR and restriction analysis, which yielded amplicons and restriction fragments of the expected sizes. Reporter functionality was additionally confirmed by RFP fluorescence in the absence of induction and arabinose-inducible GFP expression. Purified reporter plasmid was subsequently introduced into electrocompetent UPEC 536 WT and ΔCDI cells using a MicroPulser Electroporator (Bio-Rad Laboratories) and 0.1-cm gap electroporation cuvettes. Electroporation was performed using the manufacturer’s *E. coli* program for 0.1-cm cuvettes (Ec1; 1.8 kV, one pulse). Reporter-bearing UPEC strains were selected and maintained with kanamycin at 50 µg/mL.

### T24 bladder epithelial cell culture

Human T24 bladder carcinoma cells (ATCC HTB-4; American Type Culture Collection, Manassas, VA, USA) were maintained in high-glucose Dulbecco’s Modified Eagle Medium containing L-glutamine (DMEM; Gibco, Thermo Fisher Scientific, cat. no. 11965092), supplemented with 10% (v/v) fetal bovine serum (FBS; Sigma-Aldrich, cat. no. F7524) and 1% (v/v) penicillin-streptomycin (Gibco, Thermo Fisher Scientific, cat. no. 15140122). Cells were cultured at 37°C in a humidified atmosphere containing 5% CO₂ and used between passages 8 and 25. Cultures were confirmed negative for mycoplasma contamination. Cells were passaged using TrypLE Express Enzyme (Gibco, Thermo Fisher Scientific, cat. no. 12605010).

For infection experiments, 5 x 10^5^ T24 cells were seeded onto tissue culture-treated 6-well Transwell inserts with 0.4-µm-pore PET membranes (Merck Millipore, cat. no. PTHT06H48) and maintained for 7 days before infection. Monolayer development was additionally monitored by transepithelial electrical resistance (TEER) using a CellZscope system (Fig S8). One day before infection, the culture medium was replaced with antibiotic-free DMEM supplemented with 10% FBS.

### T24 infection and prolonged antibiotic exposure

For infection experiments, UPEC 536 strains were inoculated from single colonies into BHI broth and cultured statically at 37°C for approximately 48 h to promote type 1 pili expression, as previously described [44]. On the day of infection, bacterial density was estimated by OD_600_. The number of T24 cells per insert was determined using a parallel insert, and bacterial inocula were adjusted to a multiplicity of infection (MOI) of 50. Infection was initiated by adding 300 µL of the bacterial suspension prepared in Dulbecco’s Phosphate-Buffered Saline (DPBS; Gibco, Thermo Fisher Scientific, cat. no. 14190144) to the apical compartment. Mock-infected controls received 300 µL of sterile DPBS and were subjected to the same experimental procedure. T24 monolayers were incubated with bacteria for 3 h at 37°C and 5% CO₂. The apical medium was then removed and replaced directly with fresh DMEM supplemented with 10% FBS and ampicillin at 100× MIC (600 mg/L), which was added to both the apical and basolateral compartments. Cultures were incubated for 2 h to eliminate extracellular bacteria. The antibiotic-containing medium was then removed and replaced with fresh DMEM supplemented with 10% FBS and ampicillin at 10× MIC (60 mg/L). Monolayers were maintained under these conditions for 48 h. Following this prolonged antibiotic exposure, cultures were processed for the respective downstream analyses.

### Intracellular bacterial recovery and CFU enumeration

Following 48 h of prolonged ampicillin exposure, medium was removed from both compartments and the apical side of the inserts was washed twice with DPBS. T24 monolayers were lysed with 1 mL of 0.5% Triton X-100 in DPBS for 5 min at room temperature. Lysates were collected and centrifuged at 8,000 × *g* for 3 min, and the bacterial pellets were resuspended in 1 mL sterile DPBS. Tenfold serial dilutions were prepared, and 10-µL aliquots were plated on BHI agar in technical triplicates. Plates were incubated at 37°C for 20 h before colony enumeration. Viable intracellular bacteria were expressed as CFU/mL. Three independent infection experiments were performed, with three inserts per strain in each experiment. Technical plating replicates were averaged before statistical analysis.

### Post-antibiotic reactivation assay

Post-antibiotic reactivation of intracellular UPEC was monitored using strains carrying a reporter plasmid pGRFDual. Following the initial 48-h exposure to ampicillin at 10× MIC in the Transwell system, T24 monolayers were detached using TrypLE Express Enzyme (Gibco, Thermo Fisher Scientific, cat. no. 12605010). Three independent inserts were used per each UPEC strain reactivation assessment. The cell suspension from each insert was distributed across eight wells of a black, clear-bottom 96-well microplate (CELLSTAR µClear, Greiner Bio-One, cat. no. 655090) in 150 µL per well of medium containing ampicillin at 10× MIC. The cells were incubated for an additional 48 h at 37°C to allow reattachment.

At the start of the reactivation assay, the ampicillin-containing medium was removed, wells were washed with DPBS, and 150 µL of ampicillin-free recovery DMEM medium supplemented with kanamycin (50 µg/mL), L-arabinose (0.2%, w/v), and β-lactamase (1 U/mL; Sigma-Aldrich, cat. no. P4524) was added. Addition of the recovery medium defined time zero.

For the bacterial growth controls in the reactivation medium in the presence of epithelial cells, uninfected T24 cells were seeded in separate wells of the same plate on the same day that the previously infected cells were transferred. At time zero, three control wells per UPEC strain were inoculated with diluted overnight cultures and monitored in the same recovery medium as the experimental wells. Mean CFU counts from T24 monolayer lysates after ampicillin exposure guided the choice of dilution level. These controls were included to verify that growth of both strains was detectable by OD_600_ and fluorescence in the recovery medium in the presence of T24 cells (Fig S4). An additional row of wells containing only uninfected T24 cells was monitored in parallel to check for bacterial contamination and assess background signals.

OD_600_ and fluorescence were then recorded every 30 min for up to 72 h at 37°C. GFP fluorescence was measured at 395/509 nm (excitation/emission), and RFP fluorescence at 580/610 nm (excitation/emission). Measurements were performed using a Synergy 4 multimode microplate reader (BioTek Instruments, Winooski, VT, USA) operated with Gen5 software. Outgrowth was considered detectable when three consecutive OD_600_ readings were at or above 0.300. Time to detectable outgrowth was estimated by linear interpolation between the preceding below-threshold reading and the first of the three qualifying readings. GFP and RFP fluorescence were monitored in parallel, and increases in both reporter signals in the same wells were used to confirm outgrowth detected by exceeding the OD_600_ threshold.

### Live-cell fluorescence microscopy of post-antibiotic reactivation

For live-cell fluorescence microscopy, T24 cells carrying intracellular reporter-expressing UPEC 536 were transferred from Transwell inserts to tissue culture-treated µ-Dish 35 mm, high imaging dishes (ibidi, cat. no. 81156) following the initial 48-h exposure to ampicillin at 10× MIC. Cells were maintained for an additional 48 h in medium containing ampicillin at 10× MIC to allow reattachment. The ampicillin-containing medium was then removed, cells were washed with DPBS, and antibiotic-free recovery medium supplemented with kanamycin (50 µg/mL), L-arabinose (0.2%, w/v), and β-lactamase (1 U/mL) was added. This medium change was defined as time 0 of post-antibiotic recovery.

Live-cell fluorescence images were acquired 18 h after antibiotic withdrawal using an inverted epifluorescent microscope Zeiss Axio Observer Z1 (Zeiss, Germany). Cells were imaged without fixation or additional fluorescent staining. RFP and GFP fluorescence were used to visualize reporter-bearing bacteria and renewed expression of the arabinose-inducible GFP reporter, respectively. Images were acquired and processed using iQ3 Live Cell Imaging Software (Andor Technology, UK).

### Antimicrobial susceptibility testing

Ampicillin susceptibility of UPEC 536 WT, ΔCDI, and the complemented strain was determined in BHI medium by broth microdilution using twofold serial concentrations of ampicillin (1.5, 3, 6, 12, and 24 mg/L). Bacterial suspensions were adjusted to a final inoculum of approximately 5 x 10^5^ CFU/mL. Growth controls without ampicillin and cell-free sterility controls were included in each experiment. Plates were incubated at 37°C for 20 h. Three independent biological experiments were performed for each strain, with technical replicates averaged within each experiment. The MIC was defined as the lowest tested ampicillin concentration showing no visible bacterial growth after 20 h of incubation at 37°C, with an additional OD_600_ measurement obtained at the endpoint to document inhibition of bacterial growth.

### Bacterial growth kinetics

Planktonic growth of UPEC 536 WT, ΔCDI, and the complemented strain was monitored in BHI medium at 37°C by continuous OD_600_ measurements using a Synergy 4 multimode microplate reader (BioTek Instruments) operated with Gen5 software. Three independent biological experiments were performed for each strain, with technical replicates included within each experiment. Cell-free BHI wells were included as blanks. OD_600_ was recorded every 20 min for 10 h, and the corresponding blank value was subtracted from each measurement before analysis. Technical replicates were averaged within each biological experiment. Growth curves were presented as the mean ± SD of three independent biological experiments. Area under the growth curve (AUC) over the 0-10 h interval was calculated from blank-corrected OD_600_ values. To determine exponential-phase growth rates, blank-corrected OD_600_ values were natural-log transformed, and linear regression was performed over a common log-linear growth interval of 2.67-4.33 h. The exponential-phase growth rate (μ, h⁻¹) was defined as the slope of the fitted regression line. The selected interval showed highly linear growth in all biological replicates (R² > 0.99). Growth-curve analyses were performed using GraphPad Prism 8.0.1.

### Ampicillin cytotoxicity toward T24 cells

The effect of high-dose ampicillin treatment on T24 cell viability was assessed using the MTT assay. T24 cells were seeded into 48-well plates at approximately 1 x 10^6^ cells per plate in 300 µL of complete DMEM per well and allowed to adhere for 48 h. The culture medium was then replaced with DMEM supplemented with 10% FBS containing ampicillin at 600 or 1200 mg/L (100× or 200× MIC, respectively), and cells were incubated for 24 h. Corresponding control cells were maintained in the same antibiotic-free medium without ampicillin. Cells exposed to a final concentration of 0.5% Triton X-100 (BioXtra, Sigma-Aldrich, cat. no. T9284) served as a positive control for cytotoxicity. Following exposure, the treatment medium was removed, and cells were washed with DPBS. MTT (Invitrogen, Thermo Fisher Scientific, cat. no. M6494) was prepared in DMEM at 0.5 mg/mL and added at 300 µL per well. Cells were incubated for 1 h at 37°C. The MTT-containing medium was then removed, and the resulting formazan crystals were dissolved in 300 µL DMSO. Plates were shaken at 500 rpm for 5 min to facilitate complete solubilization. Aliquots of the resulting solutions were transferred to clear 96-well plates, and absorbance was measured at 570 nm with reference correction at 630 nm. Cell viability was calculated from reference-corrected absorbance (A570 - A630) averaged across replicate wells for each condition and expressed as a percentage of the corresponding untreated control mean within each independent experiment. Three independent biological experiments were performed on separate 48-well plates, with six replicate wells per condition in each experiment. Replicate wells were averaged within each independent experiment before statistical analysis.

### Total RNA isolation from infected T24 monolayers

Following 48 h of exposure to ampicillin at 10× MIC, antibiotic withdrawal was achieved by removing the antibiotic-containing medium from infected and mock-infected monolayers and replacing it directly, without washing, with antibiotic-free DMEM supplemented with 10% FBS and β-lactamase (1 U/mL). This medium change was defined as time 0 h. Infected monolayers were collected at 0, 4, 8, and 24 h after antibiotic withdrawal.

Total RNA was isolated from the infected T24 monolayers using the High Pure RNA Isolation Kit (Roche Molecular Systems) according to the manufacturer’s instructions. The resulting RNA preparations contained RNA derived from both T24 cells and intracellular UPEC. RNA concentration and purity were assessed using a NanoDrop One spectrophotometer (Thermo Scientific), and residual genomic DNA was removed using the DNA-free DNA Removal Kit (Invitrogen).

For reverse transcription, 1000 ng of total RNA was used per reaction. cDNA was synthesized using the RevertAid First Strand cDNA Synthesis Kit (Thermo Fisher Scientific) with random hexamer primers at 42°C for 60 min, followed by enzyme inactivation at 70°C for 5 min. The resulting cDNA corresponded to 25 ng total RNA equivalents/µL and was stored at −20°C until analysis. No-reverse-transcriptase controls were prepared to assess residual genomic DNA contamination. Two independent biological experiments were performed. Within each experiment, each treatment-time point combination was represented by a separate monolayer.

### RT-qPCR analysis

Quantitative PCR was performed using PowerUp SYBR Green Master Mix (Applied Biosystems, Thermo Fisher Scientific, cat. no. A25742) in a final reaction volume of 25 µL. cDNA was diluted 1:5, and 2 µL of diluted cDNA, corresponding to 10 ng total RNA equivalents, was used per reaction. Forward and reverse primers were used at a final concentration of 0.4 µM each. Reactions were performed in technical duplicate using a CFX96 Real-Time PCR Detection System (Bio-Rad). The thermal cycling program consisted of an initial denaturation at 94°C for 2 min, followed by 40 cycles of 94°C for 15 s and 60°C for 60 s, with fluorescence acquisition at the end of each cycle. A melting-curve analysis was performed from 65°C to 95°C in 0.5°C increments, with a 5-s hold and fluorescence acquisition at each step. No-template controls were included for each primer pair.

For host transcriptional analyses, *IL6* and *CXCL8* transcript levels were quantified in RNA isolated from WT-infected, ΔCDI-infected, and mock-infected T24 monolayers and normalized to *ACTB*. For bacterial transcriptional analyses, *murA, ftsZ, rpoD,* and *lon* transcripts were quantified in total RNA isolated from T24 monolayers infected with WT or ΔCDI UPEC and normalized to 16S rRNA; *cdiA* was analyzed in WT-infected monolayers. Host relative transcript levels were calculated using the 2^-ΔΔCq^ method, whereas bacterial transcript abundance was expressed as 2^-ΔCq^ x 10^6^. Statistical analyses were performed on ΔCq values. Technical replicates were averaged before subsequent calculations and statistical analysis. For assays performed on separate qPCR plates, a common inter-plate calibrator was included to account for between-plate variation. Primer sequences are provided in Table S3.

### Cytokine quantification by ELISA

Concentrations of IL-6 and IL-8 in culture media were quantified using the BD OptEIA Human IL-6 ELISA Set (BD Biosciences, cat. no. 555220) and BD OptEIA Human IL-8 ELISA Set (BD Biosciences, cat. no. 555244), respectively, together with BD OptEIA Reagent Set B (BD Biosciences, cat. no. 550534), according to the manufacturer’s instructions. Assays were performed using clear flat-bottom 96-well MaxiSorp plates (Thermo Scientific, cat. no. 442404).

Culture medium was collected separately from the apical and basolateral compartments of WT-infected, ΔCDI-infected, and mock-infected T24 monolayers. Samples were collected immediately before antibiotic withdrawal, following 48 h of exposure to ampicillin at 10× MIC. Then at antibiotic withdrawal, the medium was aspirated from both the apical and basolateral compartments and replaced with 3 mL per compartment of fresh antibiotic-free DMEM supplemented with 10% FBS and β-lactamase (1 U/mL). The medium was exchanged without an intervening wash to minimize additional handling of the monolayers. The 0-h samples were collected immediately after medium exchange. The rest of the samples were collected 4, 8, and 24 h after antibiotic withdrawal. For post-antibiotic cytokine kinetics, separate Transwell inserts were assigned to each sampling time point. Each insert was sampled once and subsequently removed from the experiment; therefore, the time-course design did not involve repeated measurements of the same monolayer. At each sampling point, 300 µL of medium was collected separately from the apical and basolateral compartments and stored at −20°C until analysis.

Two independent biological experiments were performed. Within each experiment, each treatment-time point combination was represented by a separate monolayer. Apical and basolateral samples were analyzed separately. ELISA measurements were performed in technical triplicate, and technical replicates were averaged to obtain a single concentration value for each biological sample before statistical analysis. Cytokine concentrations were determined from the corresponding standard curves. Absorbance was measured at 450 nm with wavelength correction at 570 nm.

### Statistical analysis

Statistical analyses were performed using TIBCO Statistica version 13.3 (TIBCO Software Inc.) and GraphPad Prism version 8.0.1 (GraphPad Software, USA). Technical replicates were averaged before statistical analysis. Where multiple replicate wells or Transwell inserts represented the same condition within a single independent experiment, these were averaged to obtain one experiment-level value. Independent biological experiments were treated as the unit of replication. Unless otherwise indicated, data are presented as mean ± SD, with individual biological replicates shown where applicable. All statistical tests were two-sided, and *P* < 0.05 was considered statistically significant.

Intracellular CFU values were log10-transformed before analysis and compared between WT and ΔCDI using a paired two-tailed *t* test, with independent infection experiments defining the matched pairs. Planktonic growth parameters, including area under the growth curve (AUC) and exponential-phase growth rate, were compared among WT, ΔCDI, and complemented strains using repeated-measures one-way ANOVA, with biological experiment treated as the matched factor.

RT-qPCR data were analyzed using ΔCq values. Host transcript data were analyzed using factorial ANOVA including treatment, time, treatment-by-time interaction, and biological experiment as a blocking factor. Bacterial transcript data were analyzed analogously using strain, time, strain-by-time interaction, and biological experiment as a blocking factor. Where significant strain-by-time interactions were detected, planned WT-versus-ΔCDI comparisons were performed at individual time points with Holm-Šídák correction for four comparisons within each gene. For *cdiA*, which was analyzed only in WT-infected monolayers, the effect of time was assessed with biological experiment included as a blocking factor. Where applicable, other multiple comparisons were adjusted using Tukey’s post-hoc test.

Technical ELISA triplicates were averaged before log₁₀ transformation. IL-6 and IL-8 concentrations were analyzed separately for each cytokine, compartment, and sampling point (pre-withdrawal and 0, 4, 8, and 24 h after withdrawal). Each analysis used a two-way ANOVA with treatment group (WT, ΔCDI, and mock) as the factor of interest and biological experiment as a blocking factor. Pairwise comparisons among treatment groups were performed using Tukey’s HSD test.

For the MTT assay, replicate well measurements within each condition were screened for outliers using Grubbs’ test before calculation of the experiment-level mean. Any values identified as outliers were excluded before averaging. The resulting mean for each condition was expressed as a percentage of the corresponding untreated-control mean. These experiment-level percentages were analyzed by ANOVA followed by Dunnett’s multiple comparisons test to compare each treatment with the untreated control.

Detailed statistical tests, numbers of independent biological experiments, and multiple-comparison procedures relevant to individual datasets are specified in the corresponding figure legends.

## Acknowledgments

OpenAI ChatGPT was used only for language editing and clarity improvement; all scientific content was reviewed and approved by the authors.

## Author Contributions

Conceptualization: MR. Data curation: MO. Formal analysis: MO, MR. Funding acquisition: MR. Investigation: MO, JC, RK. Methodology: MO, JC, MR. Project administration: MR. Resources: JC, JP. Supervision: JP, MR. Validation: MR. Writing – original draft: MO, MR. Writing – review & editing: MO, JC, RK, JP, MR.

## Data Availability

Data underlying the reported findings will be deposited in https://zenodo.org/ and made publicly available without restriction upon publication.

